# Neurexins Facilitate α-Synuclein Pathology

**DOI:** 10.64898/2026.12.11.773381

**Authors:** Maria Iuliano, Dayana Pérez-Acuña, Devin Juros, Julia Walders, Thomas Biederer

## Abstract

α-Synucleinopathies are characterized by intracellular aggregation of misfolded α-synuclein, including in cortical and subcortical regions. Using an α-synuclein seeding model, we show that the presynaptic membrane protein Neurexin-1 is proximal to fibrils in cultured neurons and contributes to α-synuclein pathology in dependence on its extracellular heparan sulfates. In vivo studies show that Neurexins support pathology propagation to the cortex. These results implicate Neurexins as a synaptic mediator in α-synucleinopathies.

## Main Text

α-Synucleinopathies, including Parkinson’s disease (PD), PD dementia, and Dementia with Lewy bodies, are chronic brain disorders characterized by the propagation of α-synuclein (α-syn) pathology between synaptically connected neuronal populations. This involves the uptake of exogenous α-syn fibrils, leading to the seeding and intracellular aggregation of endogenous α-syn. Progression of pathology to neocortical regions is closely associated with transition to dementia ^1, 2^. Progression occurs in a cell-type- and brain-region-specific manner ^3, 4^, supporting that cell-autonomous factors contribute to neuronal vulnerability. Yet, the mechanisms that facilitate α-syn pathology progression in the cortex are poorly understood. We focused on excitatory neurons, which bear substantial pathology ^3^. Previous studies reported that the presynaptic adhesion molecule Neurexin-1 interacts with α-syn fibrils ^5–7^. We considered it a candidate to analyze α-syn pathology in excitatory neurons because it is expressed in this neuron type and is present at excitatory synapses ^8, 9^, unlike other identified candidates ^10^. While Neurexin-1 has been reported to interact with α-syn fibrils, its effects on how α-syn pathology arises remain unknown.

We first tested whether exogenously added α-syn fibrils are close to Neurexin-1α at synaptic membrane surfaces. Our approach applied a proximity ligation assay (PLA) by labeling non-permeabilized neurons with antibodies against aggregated, pathological α-syn and the extracellular N-terminal HA epitope of Neurexin-1α, reading out epitopes within 40 nm of each other (**Fig. 1a**). We tested this in primary neuronal cultures, which are predominantly comprised of excitatory neurons, and used a lentivirus-based knockdown/re-expression approach to limit overexpression. Neurons expressing HA-tagged Neurexin-1α were treated with preformed α-syn fibrils and processed for PLA detection. PLA signal was frequently localized at presynaptic sites positive for vGlut1 (**Fig. 1b**). Nearest-neighbor analysis showed that 63% the PLA signal was within 1.0 μm of the centroid of the nearest vGlut1 punctum detected by immunostaining, supporting that Neurexin-1α is close to α-syn fibrils at presynaptic sites (**Fig. 1c**).

**Fig. 1.**
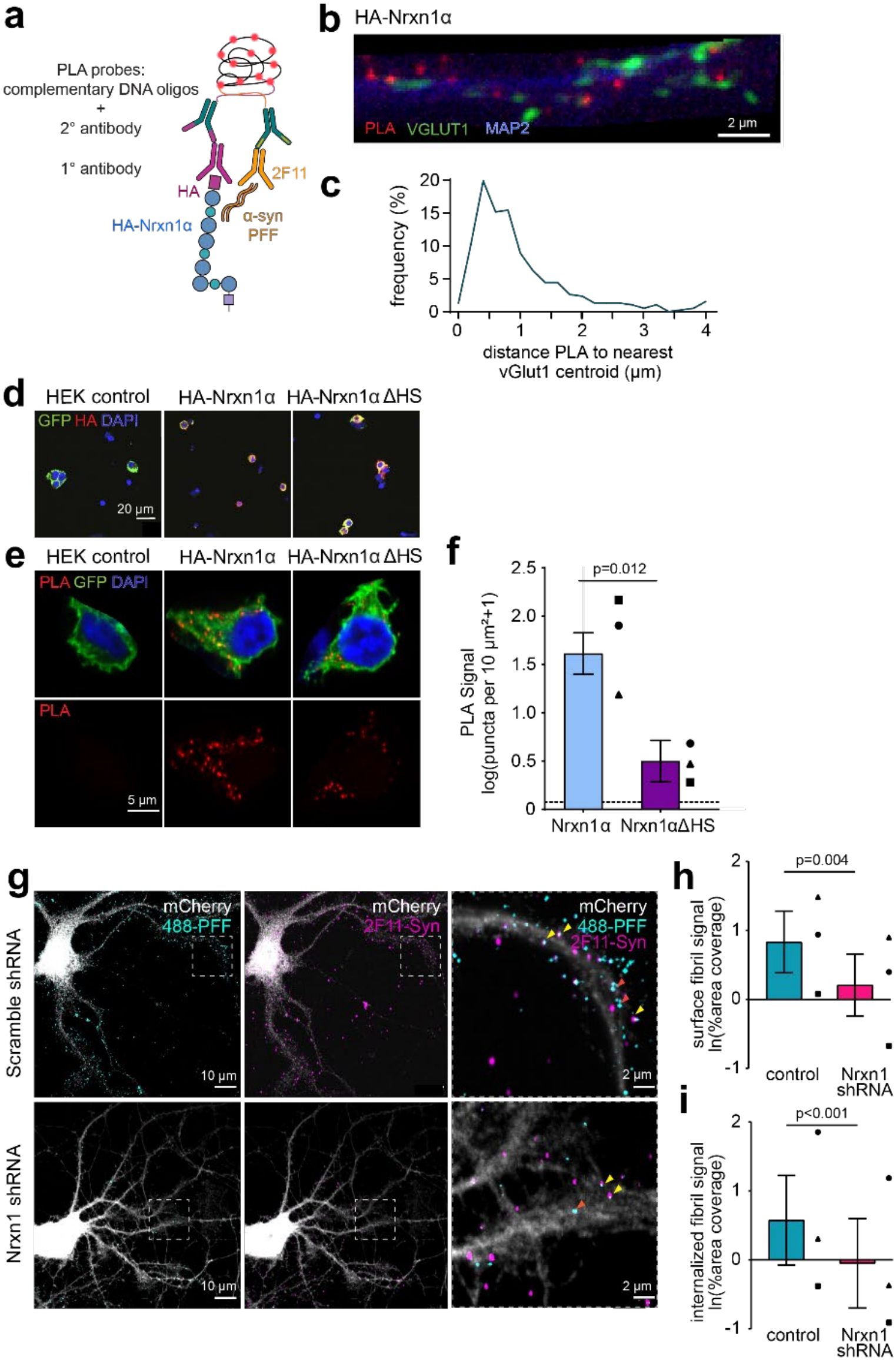
Proximity of Neurexin-1α and α-syn fibrils at presynaptic sites. (**a**) Schematic of the proximity ligation assay (PLA). Signal amplification occurs when antibody targets are <40 nm apart, enabling probe hybridization and ligation for fluorescent detection. (**b**) Synaptic proximity of HA-Neurexin-1α and exogenously added α-syn fibrils in cultured neurons at 14 days *in vitro* (div). PLA signal shown in red, and immunostaining shows presynaptic vGlut1 (green) and dendritic MAP2 (blue). (**c**) Nearest neighbor analysis of centroid distances between PLA signal and the nearest vGlut1 punctum from images as in (b) (n=29 dendritic segments). (**d**) Neurexin-1 constructs are expressed along the cell surface. Confocal images show HEK 293 cells transfected with myristoylated GFP (green) to label plasma membranes (control, left) or co-transfected with HA-Neurexin-1α (center) or Neurexin-1αΔHS (right). HA signal shown in red. DAPI marks nuclei in blue. (**e**) PLA signal (red) was detected in HEK293 cells transfected with HA-Neurexin-1α after addition of α-syn PFFs but was less apparent in cells expressing the ΔHS mutant. Cells transfected with empty vector served as negative control. Soluble GFP (green) marks transfected cells. DAPI (blue) labels nuclei. (**f**) Quantification of PLA puncta density normalized to GFP-positive cell area from images as in (e). Estimated Marginal Means (EMM) ± SEM from a linear mixed model (LMM) of natural log (ln)(y+1)-transformed values (n=205 observations from 8 coverslips across 3 processing sessions, with session averages depicted as unique symbols). Dotted line marks the true-negative baseline from conditions where no PLA signal is expected. PLA signal was strong in wildtype HA-Neurexin-1α-expressing cells but low for the ΔHS mutant. (**g**) Primary hippocampal neurons following *Nrxn1* shRNA knockdown incubated 60 min with Dylight 488-α-syn fibrils. Prior to permeabilization, neurons surface-bound α-syn fibrils were immunodetected using an α-syn aggregate antibody (yellow arrows). Internalized fibrils were identified as 488-α-syn fibrils that did not co-localize with the surface-restricted aggregate antibody signal (orange arrows). (**h,i**) Measurements of surface-bound α-syn fibrils by quantification of surface labeling by the α-syn aggregate antibody (h) and internalized α-syn fibrils by quantification of Dylight 488 signal negative for α-syn aggregate immunolabeling (i). EMM ± SEM derived from LLM fitted to natural log (ln)-transformed data (n=288 observations from 24 coverslips across 3 independent experiments. Symbols represent per-round averages of individual experiments. Both surface (h) and internalized (i) 488-PFFs were significantly reduced in Nrxn1 shRNA-transduced cultures compared to control.

Most Neurexin molecules are modified with heparan sulfates (HS) and belong to the group of heparan sulfate proteoglycans (HSPGs) ^11^, a comparatively small class of cell-surface and extracellular matrix proteins. Extracellular HS modifications facilitate cell surface interactions with pathologic protein aggregates and can direct their internalization ^12, 13^. We corroborated that enzymatic removal of heparan sulfates from neuronal surfaces reduced binding of exogenously added α-syn fibrils (**Extended Data Fig. 1**) ^13, 14^. To determine the role of the HS modification of Neurexin-1, we generated a HS mutant construct (Neurexin-1αΔHS) by introducing a Serine-to-Alanine mutation of the single HS-modification site C-terminal of the LNS6 domain to prevent the addition of HS chains at this site ^11^ (**Extended Data Fig. 2**). Comparable expression of wildtype and ΔHS mutant Neurexin-1α was confirmed and live labeling in neurons showed that the point mutation did not alter the neuronal expression and the density of Neurexin-1αΔHS puncta at synaptic surfaces compared to the wildtype protein (**Extended Data Fig. 3**). Neurexins are expressed as long α- and short β-isoforms, and we analyzed the Neurexin-1α isoform as it is more abundant than the β-isoform ^15, 16^. Wild-type and ΔHS Neurexin-1α were localized to the cell surface after expression in HEK293 cells (**Fig. 1d**). PLA experiments in these cells showed that heterologously expressed Neurexin-1α is proximal to exogenously added α-syn fibrils, independent of other synaptic adhesion complex components (**Fig. 1e,f**). Notably, we observed significantly reduced PLA signal with Neurexin-1α carrying the ΔHS mutation (**Fig. 1f**), providing evidence that heparan sulfate modification is required for Neurexin-1α to be proximal to these fibrils.

The PLA data raised the question of the extent to which Neurexin-1 mediates the overall interaction and internalization of α-syn fibrils. Primary neurons were incubated with Dylight 488-labeled α-syn fibrils under control conditions or after *Nrxn1* knockdown. Cells were not permeabilized, and an aggregate-selective α-syn antibody was used to detect Dylight 488-labeled α-syn fibrils bound to the surface (**Fig. 1g**). *Nrxn1* knockdown decreased the amount of surface-bound α-syn fibrils significantly compared to control neurons (**Fig. 1h**). The aggregate-selective immunolabeling allowed to distinguish surface fibrils, defined as being positive for both the Dylight 488 signal and the antibody signal, from internalized fibrils positive only for Dylight 488. Quantification determined that *Nrxn1* knockdown also significantly reduced the amount of internalized α-syn fibrils (**Fig. 1i**). These results support that Neurexin-1α is not only within less than 40 nm of exogenous α-syn fibrils at synapses but also contributes significantly to their surface binding and uptake.

We next measured whether Neurexin-1α contributes to α-syn pathology and modeled this in cultured neurons by addition of α-syn fibrils, which template endogenous α-syn once taken up and promote its aggregation ^17, 18^. Immunostaining for α-syn phosphorylated at Ser129 (p-α-syn) detects intracellular aggregates. Only endogenous α-syn aggregates, but not exogenously added α-syn fibrils, are phosphorylated at this site when misfolded α-syn forms insoluble inclusions ^19^. As expected, we observed robust p-α-syn accumulation in primary rat neuronal cultures following α-syn fibril treatment from 21 to 28 days *in vitro* (div), with predominant Lewy neurite-like pathology (**Fig. 2a,b**). Neurons treated with α-syn monomer as a negative control did not exhibit p-α-syn staining, as expected (not shown). Neurexin-1 roles were analyzed after knockdown in mature neuronal cultures at 19 div before treating them with α-syn fibrils at 21 div (**Fig. 2a**). No synapse loss was observed after this late Neurexin-1 knockdown, unlike its knockdown in early developing neurons (**Extended Data Fig. 4**). Using this experimental design, p-α-syn aggregation was strikingly reduced in Neurexin-1 knockdown neurons (**Fig. 2b,c**) to an extent that is, to our knowledge, second only to deletion of the *Snca* gene encoding α-syn. Re-expression of shRNA-resistant Neurexin-1α restored α-syn fibril-induced pathology (**Fig. 2b,c**). Restoration was significant, but not complete, which may be because many Neurexin-1 splice isoforms exist and the isoform used in our studies may be only one of several that are key for α-syn pathology. Short Neurexin-1 β-isoforms that are knocked down alongside the long α-isoform may additionally contribute, as they were reported to interact with α-syn fibrils ^6, 20^. Re-expression of the Neurexin-1αΔHS mutant did not restore susceptibility to fibril-induced pathology, demonstrating that HS modification is required for this pathological role of Neurexin-1α.

**Fig. 2.**
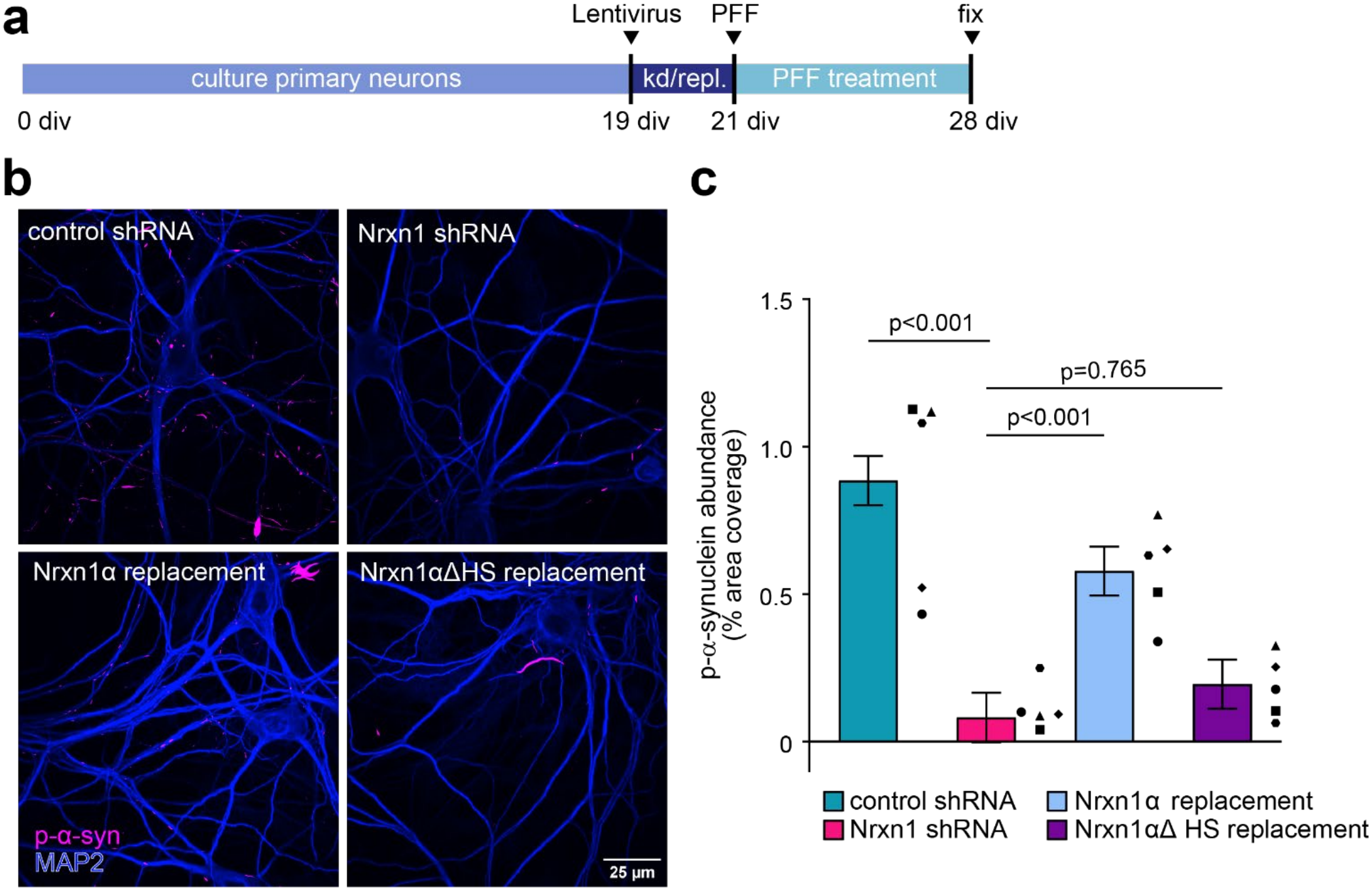
Neurexin-1α renders mature neurons vulnerable to α-syn aggregation. (**a**) Timeline for pathology analysis in cultured neurons. (**b**) Representative confocal images of pSer129-positive α-syn aggregates (magenta) in neuronal cultures expressing the indicated Nrx1 knockdown shRNA and shRNA-resistant constructs. Dendritic MAP2 is shown in blue. (**c**) Quantification of p-α-syn abundance expressed as percent area coverage within MAP2-positive neuronal ROIs from images as in (b). EMM ± SEM derived from a mixed linear model (n=672 observations from 44 coverslips across 5 independent experiments; Tukey-adjusted post hoc comparison). Symbols represent per-round averages of individual experiments.

α-Syn pathology in this cellular model is accompanied by a reduction in excitatory synapse number (**Extended Data Fig. 5**), as reported ^17, 18^. Quantification of presynaptic vGlut1 showed that knockdown of Neurexin-1 abrogates this synaptic phenotype, and that re-expression of shRNA-resistant Neurexin-1α but not the ΔHS mutant restored this synaptic pathology (**Extended Data Fig. 6**). This supports that Neurexin-1α contributes to α-syn fibril-induced synapse loss, in agreement with its HS-dependent role in α-syn pathology.

Finally, we tested the roles of Neurexins in pathology propagation, using an *in vivo* model that applies fibril injection into the dorsolateral striatum to seed α-syn in cortical layer 5 projection neurons innervating this site ^3, 21, 22^. Immunostaining for pSer129 α-syn detects aggregates of endogenous α-syn in cortical neurites, while injected fibrils are not phosphorylated and are not detected. We modified this approach and combined it with striatal co-injection of retrograde AAV-GFP to label pathology-exposed cortical projection neurons (**Fig. 3a**). Two weeks after injection into control mice, we detected the first pSer129 α-syn aggregates, including neuritic forms, in frontal cortex areas expressing the GFP tracer (**Fig. 3b**). We applied this co-injection approach to a triple Neurexin 1/2/3 conditional knock-out mouse line (*Nrxn1/2/3*^flox/flox^) ^23, 24^. Deletion of Neurexins, which does not alter excitatory synapse number ^25^, was induced in neurons by retroorbital injection of AAV delivering synapsin promoter-driven Cre and dTomato as a marker. This targeted most prominently the cortex (**Extended Data Fig. 7**). We validated reduction of *Nrxn1/2/3* expression in the retroorbitally targeted hemisphere compared to the non-Cre injected side using RNAscope, with residual signal likely representing glial Neurexins (**Extended Data Fig. 8a**). To analyze the contribution of neuronal Neurexins to α-syn pathology in the cortex, we first performed Cre-mediated deletion, followed by striatal co-injection of α-syn fibrils with retrograde AAV-GFP. Mice were analyzed two weeks later. Notably, p-α-syn pathology in GFP-positive cortico-striatal projection neurons was significantly reduced by 49% after cortical Neurexin deletion (**Fig. 3c**). GFP retrolabeling was not different between conditions, supporting unaltered axonal connectivity (**Extended Data Fig. 8b-d**).

**Fig. 3.**
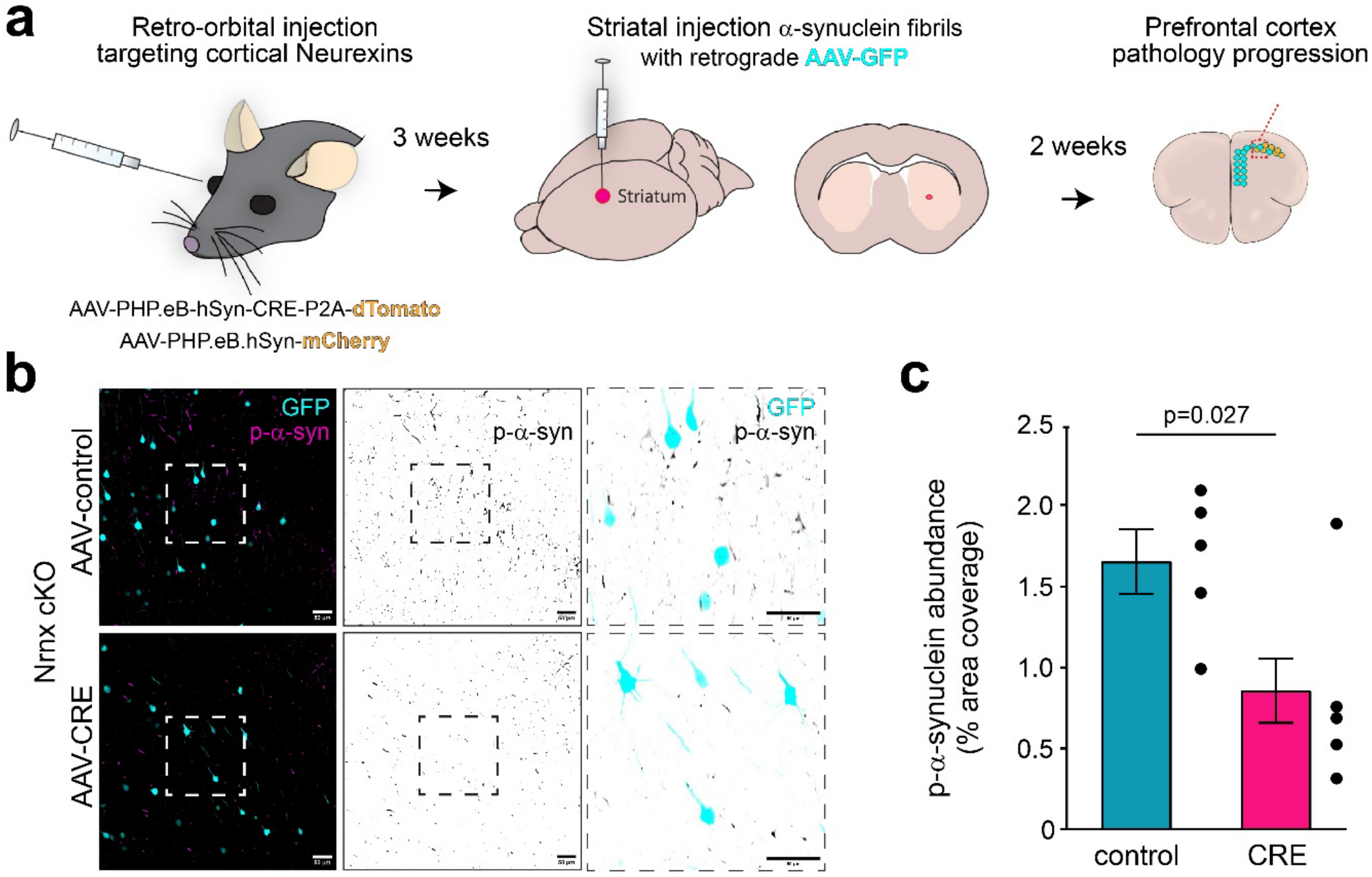
Conditional deletion of Neurexin attenuates α-syn aggregation in the prefrontal cortex. (**a**) Experimental design for in vivo analysis. CRE-mediated knockout was achieved via retro-orbital injection in 10-month-old Nrxn1/2/3 cKO mice, followed by striatal injection of PFFs and retroAAV for retrograde tracing of targeted projections. (**b**) Representative confocal images of M2 layer 5 of the prefrontal cortex (PFC). Cells transduced by retrograde AAV-GFP are shown in cyan and p-α-syn in black/white panels. (**c**) Quantification of p-α-syn accumulation in the PFC. EMM ± SEM from a linear mixed-effects model, which included GFP retro count as a covariate to adjust for variation across samples and accounted for repeated measures and batch processing from each animal (n=89 observations collected across 3 batches from 5 control and 5 CRE animals). Individual points show average values per animal.

Together, while propagation of α-syn pathology between synaptically connected neuronal populations is well documented ^4, 26^, the surface interactions that initiate and promote it remain unclear. Defining these molecular mechanisms is a critical gap because synaptic connectivity guides the anatomical progression of pathology in persons with PD. Insights into how pathology reaches cortical circuits and what makes excitatory neurons vulnerable are essential for developing interventions to prevent cognitive deterioration. Different surface interactors may underlie the spread of pathology to distinct neuron types, and several neuronal surface proteins that bind α-syn fibrils have been identified ^10, 27^. Here, we analyzed Neurexins because they are expressed in excitatory neurons, are synaptic, and have been reported to interact with α-syn fibrils. Our results demonstrate that Neurexin-1 is required for the prominent appearance of α-syn pathology in excitatory neurons. Other Neurexin family members may also contribute to α-syn pathology, possibly in a neuron-type- and brain region-dependent manner. Identifying these molecular vulnerabilities can reveal targetable pathways. While this study does not address how Neurexins affect the kinetics and trafficking of α-syn fibrils prior to seeding, their contributions to these processes and roles in endolysosomal pathways can be considered for future studies. Together, our findings support that Neurexins are synaptic surface proteins that contribute to α-syn fibril uptake and promote, at least at early stages of progression, α-syn pathology, including in the cortex.

## Methods

### Antibodies

Table 1 provides primary antibodies and application notes for immunocytochemistry (ICC) and immunohistochemistry (IHC). Secondary antibodies were conjugated to Alexa dyes 488, 568, and 647 (Thermo Fisher) and used at a 1:1000 dilution. Isotype-specific secondary antibodies were used to detect monoclonal primary antibodies.

**Table 1.** Primary antibodies for immunocytochemical (ICC) and immunohistochemical (IHC) applications.

| **Target** | **Vendor** | **Cat. No.** | **RRID** | **Host** | **Clonality** | **Application** |
|---|---|---|---|---|---|---|
| VGLUT1 | Millipore | AB5905 | AB_2301751 | Guinea Pig | Polyclonal | ICC: 1:1000<br>(O/N ,4 °C ) |
| Bassoon | Enzo Life Sciences | SAP7F407 | AB_2313990 | Mouse | Monoclonal IgG2a, κ | ICC: 1:500 |
| FluoTag-X2 PSD95 Atto488 | NanoTag Biotechnologies | N3702-AT488 | AB_3076105 | Alpaca |  | ICC: 1:500 |
| Homer | Synaptic Systems | 160 003 | AB_887730 | Rabbit | Polyclonal | ICC: 1:1000 |
| pSer129 α-syn (clone 81A) | BioLegend | 825701 | AB_2564891 | Mouse | Monoclonal IgG2a, κ | ICC: 1:1000<br>IHC:1:1500 |
| α-synuclein (aggregate-selective, clone 2F11) | StressMarq Biosciences | SMC-617D | AB_3716711 | Mouse | Monoclonal IgG1 | ICC: 1:1000 |
| Neurexin 1 | Millipore | ABN161 | AB_11211973 | Rabbit | Polyclonal | ICC: 1:200; IB: 1:500 |
| GAPDH | Millipore | MAB374 | AB_2107445 | Mouse | Monoclonal IgG1 | IB: 1:4000 |
| MAP2 | Millipore | AB5543 | AB_571049 | Chicken | Polyclonal | ICC: 1:1000<br>(O/N ,4 °C ) |
| MAP2 | Millipore | MAB364 | AB_94948 | Mouse | Monoclonal IgG1 | ICC: 1:1000<br>(O/N ,4 °C ) |
| FluoTag-X2 ALFA Alexa647<sup>**28**</sup> | NanoTag Biotechnologies | N1502-AF647-L | AB_3075981 | Alpaca |  | Live ICC: 1:150 |
| anti-HA.11 Epitope Tag | BioLegend | 901513 | AB_2565335 | Mouse | Monoclonal IgG1 | ICC: 1:1000; IB: 1:500 |
| anti-HA-Tag (C29F4) | Cell Signaling Technology | 3724 | AB_1549585 | Rabbit | Monoclonal | ICC: 1:1000; IB: 1:500 |
| RFP | Rockland | 600-401-379 | AB_2209751 | Rabbit | Polyclonal | ICC:1:2000<br>IHC: 1:1000 |
| Cre | Synaptic Systems | 257 003 | AB_2619968 | Rabbit | Polyclonal | IHC: 1:1000 |

### Constructs and virus preparations

A compiled list of plasmids and oligos can be found in the Key Resource Table (DOI: 10.5281/zenodo.20816932). Constructs were generated using typical restriction-enzyme-based cloning procedures, including oligonucleotide design, PCR amplification, restriction digestion, and ligation into expression vectors. Lentiviral constructs were produced by GenScript (Piscataway, NJ). Plasmid DNA was isolated and purified by mini- and midi-prep kits (Macherey-Nagel, Düren, Germany) and confirmed by Sanger sequencing (Yale Keck DNA Sequencing Facility). pCAG-HA-Neurexin-1α (RRID: Addgene_58266) was modified by introducing a S1408A (Uniprot Q63372; LVASAEC→LVAAAEC) mutation to the serine glycosylation site to produce a HS variant (Neurexin-1αΔHS) that prevents the addition of HS chains ^11^. Short hairpin RNA (shRNA) against Neurexin-1 (8, 9) ^29, 30^ was cloned into a lentiviral backbone downstream of a U6 RNA polymerase III promoter (shRNA sequence GTGCCTTCCTCTATGACAACT). Non-targeting gRNA was used as a control. Selective expression of Neurexin-1α variants was done by producing shRNA-resistant HA-Neurexin-1α and HA-Neurexin-1αΔHS via silent point mutations (GTcCCaTCgTCTATGACtACT; mutations identified by lowercase letters) ^11^, and then cloned into the Neurexin-1 knockdown lentivirus downstream of a human synapsin (hSyn) promoter. Lentiviruses were then generated via polyethylenimine (PEI) transfection in HEK293 cells ^31^ and tested via dilution series for optimal (>85%) transduction efficiency. All constructs have been deposited at Addgene (Table 2).

**Table 2.** Constructs generated in this study.

| **Vector Name** | **Source** | **Identifier** |
|---|---|---|
| pCAGGS-HA-Neurexin-1α* | This paper | Addgene # 265431 |
| pCAGGS-HA-Neurexin-1α*ΔHS | This paper | Addgene # 265432 |
| AAV-U6-(-)-hSyn-mCherry | This paper | Addgene #265433 |
| AAV-U6-Nrxn1 shRNA-hSyn-mCherry | This paper | Addgene #265434 |
| FSW-U6-sgRNA-hsyn-mCherry | This paper | Addgene #265435 |
| FSW-U6-Nrxn1 shRNA-hsyn-mCherry | This paper | Addgene #265436 |
| FSW-U6-Nrxn1 shRNA-hsyn-HA-Neurexin-1α* | This paper | Addgene #265437 |
| FSW-U6-Nrxn1 shRNA-hsyn-HA-Neurexin-1α*ΔHS | This paper | Addgene #265438 |
| FSW-U6-Nrxn1 shRNA-hsyn-ALFA-Neurexin-1α* | This paper | Addgene #265439 |
| FSW-U6-Nrxn1shRNA-hsyn-ALFA-Neurexin-1α*ΔHS | This paper | Addgene #265440 |

### Preparation of recombinant α-synuclein monomer and preformed fibrils

Current safety recommendations and best practices ^32, 33^ were established for proper handling and use of preformed fibrils (PFFs) within the lab, using appropriate PPE including N95 mask, protective eyewear, sleeve guards, lab coat, and double layered gloves were used for all PFF-related work. A 1% SDS solution was used for decontamination and inactivation of waste, tools, and surfaces. Monomeric mouse α-synuclein was expressed in E. coli, purified, and stored at −80°C, as previously described ^34–36^. Preformed fibrils (PFFs) at a concentration of 5.0 mg/ml were produced from monomeric α-syn by agitation in 150 mM KCl/50 mM Tris-HCl at 37°C for seven days. PFFs in a volume of 25-30 μl were placed in a 1.5 ml sonicator tube (Active Motif, NC0869649) and sonicated in a Qsonica Q700 closed system sonicator with cup horn and circulating chiller (Newtown, CT) for 15 min at an amplitude of 30, with a pulse on and off for 3 sec and 2 sec, respectively. The required size range of resulting PFF fragments from 20 to 70 nm was verified by dynamic light scattering on a DynaPro NanoStar Dynamic Light Scattering Detector (Wyatt Technology). PFF samples were stored at -80°C as single-use aliquots until needed to avoid repeat freeze-thaw cycles. Aliquots for in vitro studies were prepared at a concentration of 200μg/ml. Immediately prior to treatment, PFFs were thawed at room temperature and sonicated at 10°C for a total of 15 minutes with 3 second pulse on/off at 45% amplitude as previously described ^37^. Total output over 90kJ resulted in consistent sufficient fragmentation as confirmed by dynamic light scattering.

### Animals

Mixed-sex Sprague-Dawley rat embryos (E18) were used to prepare primary neuron cultures. *Nrxn 1/2/3* flox/flox conditional KO mice were described ^23^ and were shared by Dr. Lulu Chen (University of California, Irvine). All animal procedures undertaken in this study were approved by the Animal Care and Use Committees at Yale University and complied with the National Institutes of Health guidelines for the Care and Use of Laboratory Animals.

### Primary neuronal culture

Primary rat hippocampal cultures were prepared from E18 Sprague-Dawley rat embryos and maintained as previously described ^38^, with modifications ^39^. Neurons were plated at a density of 20,000-40,000 cells on 12mm coverslips coated with 0.1 mg/mL poly-D-lysine (PDL) or 40 µg/ml poly-DL-ornithine (PO) with 5 μg/ml laminin, or in 6-well plates coated with PDL at a density of 500,000-1 million cells for biochemical studies. Glial growth was suppressed by adding 5 fluoro 2′deoxyuridine/uridine (FuDr) 2-4 div for a final concentration of 10μM. Starting at 7 div for dense cultures and 14 div for cells on coverslips, partial media volume was changed every 2-3 days. For knockdown/re-expression studies, hippocampal cultures were transduced at 19 div with lentivirus delivering plasmids for shRNA knockdown and re-expression of shRNA-resistant constructs, then treated at 21 div with sonicated mouse PFFs (500ng/ml). After treatment for 7 days, cultures were fixed and processed at 28 div for fluorescent immunocytochemistry and confocal microscopy for visualization of dendritic marker MAP2, phosphorylated a-synuclein, and presynaptic VGLUT1 to for p-a-syn accumulation and synaptic density analysis.

### Immunocytochemistry of cultured neurons

Samples were processed as described ^40^, with modifications as needed based on experimental requirements. Cells on coated coverslips were fixed with 4% PFA, 4% Sucrose in PBS for 15 minutes at room temperature, followed by PBS wash. Samples were blocked with 3% normal goat serum (Vector Labs S-1000) in PBS with 0.3% Triton X-100 (Sigma-Aldrich X100) for 1 hour. Primary antibody incubation was done overnight at 4°C in 3% NGS in PBS. The following day, coverslips were thoroughly washed in PBS prior to secondary antibody incubation in 3% NGS in PBS at 4°C for 2-3 hours. Coverslips were rinsed again, then mounted on slides with Aqua-Poly/Mount (Polysciences, Inc #18606-100) and allowed to cure for 2-3 days before imaging.

### Neurexin PFF proximity ligation assay (PLA)

For HEK experiments, Human embryonic kidney (HEK293) cells were cultured and maintained in Dulbecco’s Modified Eagle Medium (DMEM) supplemented with 10% heat-inactivated, qualified fetal bovine serum (FBS), 1% penicillin–streptomycin, and 1 mM sodium pyruvate. Cells at passages <20 were used for all experiments. Cells were plated in 6-well plates and transfected via PEI(10) at >70% confluence to co-express GFP with HA-Neurexin-1α, HA-Neurexin-1αHS, or pCAG vector as a negative control condition for baseline or nonspecific signal. Growth medium was replaced 1-2 hours prior to transfection. DNA was mixed with PEI (1:3 ratio) in lactate-buffered saline (LBS; 20 mM Sodium Lactate, pH 4.0, 150 mM NaCl), briefly vortexed, and incubated for 5-10 minutes at room temperature. OptiMEM was then added to the DNA/PEI mix for a final volume of 200 μL and was added dropwise to the cultures. Media was changed 16 hours post-transfection and were plated at a density of 100,000 cells on 12mm PDL-coated coverslips. 6-8 hours after plating, cells were treated with sonicated PFFs (200ng/ml). Cells were fixed 12-16 hours later for in situ proximity ligation ^41^ via DuoLink PLA (Sigma-Aldrich) against HA and α-syn aggregate (2F11) primary antibodies with identification of cell nuclei via DAPI. Individual GFP-positive cells were selected for analysis. Immunostaining confirmed cells expressing GFP were also HA-positive, with comparable transfection efficiency and expression of both Neurexin-1α variants For PLA in neurons, cultures were transduced via lentivirus at 11 div and treated with PFFs (200ng/ml) at 18 div. Cells were fixed 12-16 hours later. A modified PLA protocol was performed using the DuoLink in Situ Orange Starter Kit Mouse/Rabbit (Sigma Aldrich, St. Louis, MO, USA), allowing for HA-2F11 PLA in tandem with traditional immunodetection of dendritic MAP2, presynaptic Bassoon or VGLUT1, and postsynaptic PSD-95. Coverslips were blocked first for 30 min at room temperature in 3% NGS in PBS, then with PLA block. PLA and ICC primary antibodies were incubated together overnight at 4°C in PLA Antibody Diluent. The remaining PLA protocol including secondary probe, ligation, and polymerization steps were performed, followed by an incubation with the remaining fluorescent secondaries in 3% NGS in PBS at 4°C for 2 hours before being mounted on slides.

### Heparinase experiment

Hippocampal cultures were treated at 14 div with or without 0.4 U/ml of Heparinase I, II, III (Sigma) in conditioned media for 2 hours. Following media replacement, neurons were then treated with sonicated ATTO 488-tagged human a-syn PFFs (Stressmarq SPR-518-A488) at a concentration of 200ng/ml for 2 hours. Samples were washed briefly with cold 1x PBS to remove excess PFFs prior to fixation and immunostaining for quantification of 488PFF signal within the MAP2 area.

### Biochemistry

Cell samples were lysed in cold RIPA buffer supplemented with protease inhibitors (0.5 mM PMSF, 1 μg/ml aprotinin, 1 μg/ml pepstatin, and 2 μg/ml leupeptin) and pulse-sonicated for 15 seconds. Protein concentration was determined by BCA assay, and lysates were diluted to equal concentration in Laemmli buffer containing 5% β-mercaptoethanol. Samples were heated at 65°C for 5 minutes before loading onto 4-20% stain-free precast polyacrylamide gels (Bio-Rad) with a protein ladder standard. Gels were run at 65V for 30 minutes, then at 90V until the dye front reached the end of the gel. Proteins were transferred onto PVDF membranes at 65V for 3 hours at 4°C. Transfer was verified by Ponceau staining. Membranes were blocked for 1 hour at room temperature in 5% milk in TBS-Tween (TBST; 10 mM Tris, 150mM NaCl, 0.05% Tween, pH 8.0) and then incubated overnight at 4°C with primary antibodies in 5% milk/TBST. After 3 x 10 min washes in TBST, membranes were incubated with fluorescent secondary antibodies in TBST for 1 hour at room temperature. Following additional washes, membranes were imaged using a FluorChem M MultiFluor System (ProteinSimple, San Jose, CA).

### Internalization and surface binding assays

Rat hippocampal primary neurons were transduced at 16 div with shRNA lentiviruses. At 21 div, neurons were treated with sonicated Dylight 488-PFF and incubated for 1 hour at 37 °C washed 4 times with abundant PBS and fixed for 10 minutes with 4% PFA/4% Sucrose. To identify surface bound PFF and internalized, neurons were blocked with 3% NGS in PBS for 20 minutes, and later incubated with aggregate antibody a-syn 2F11 in 3% NGS PBS for 1 hour at RT. Following 2F11 labeling, primary neurons were permeabilized 3% NGS in 0.3% Triton-X PBS for 15 min at RT, and later incubated with primary antibodies MAP2 (1:2000) and RFP (1:2000) in 3% NGS PBS overnight at 4 °C. Next day, neurons were incubated with secondary antibodies and mounted in MWL4-88 (Electron Microscopy Sciences cat no 17977-150) and AF 300 (Electron MIcroscopy Sciences cat no 17977-25). For analysis of surface binding, Synuclein 2F11 % coverage of neuron was quantified. To obtain internalized PFF, total 488-PFF was quantified and labeled PFF co-localizing with 2F11 was discarded. The remaining PFF area inside of the neuron was used as a measure of total internalized protein.

### Mouse injections

Mixed-sex 10-month-old Neurexin 1/2/3 conditional knockout mice were injected retroorbitally with 100 ul of 1x10^12 GC/ml AAV-PHP.eB-hSyn-CRE-P2A-dTomato (Addgene #107738) or AAV-PHP.eB-hSyn-mCherry (Cyagen SVPAV-01002) (total of 1x10^11 GC/mouse). After 3 weeks, mice were stereotaxically injected with 5 ug (2.5 ul) of sonicated alpha-synuclein preformed fibrils (PFFs) mixed with AAVrg- CAG-GFP (Addgene # 37825-AAVrg) to a final titer of 8x10^8 GC/ul. Mice were anesthetized with 2-3% isoflurane. Once unresponsive to pain and with a normal breathing rate, the mouse was transferred and positioned in the stereotaxic frame. Eye lubricant was applied to both eyes to prevent corneal damage. The fur above the skull was shaved with a hair trimmer and subsequently removed with depilatory cream. The area was cleaned and disinfected with ethanol and povidone, and lidocaine was applied for local anesthesia. Ethiqa XR (3.25 mg/kg) was also administered subcutaneously pre-operatively for pain management. An incision was made above the skull to localize the injection coordinates (For striatal injections, AP: + 1.00 mm; ML: +1.50 mm; from bregma, DV: -3.00 mm from dura mater). After drilling a hole at the injection coordinates, 2.5 ul of PFFs and AAVrg GFP mixture with a rate of 0.35 ul/min with a Pump 11 Elite (Harvard Apparatus) with a 10 ul Hamilton syringe connected to medical-grade tubing (Tygon, AAD04091) equipped with a 30G needle. 5 minutes after the full volume was injected, the needle was slowly withdrawn. The incision was closed with absorbable sutures. Carprofen 5 mg/kg was administered subcutaneously every 24 hrs. for 2 days for pain management.

For Neurexin knockout validation, mice were injected into the prefrontal cortex (AP: + 2.50 mm; ML: +1.00 mm; from bregma, DV: -0.80 mm from dura mater) with 500 nl of 2.1x10^11 GC/ml AAV8-hSyn-CRE-2PA-dTom (Addgene # 107738) using a Nanoject III injector equipped with a glass pulled pipette.

### Immunohistochemistry of brain tissue

For brain collection, mice were perfused with ice-cold PBS followed by 4% PFA, and brains were postfixed for 24h in 4% PFA, washed with PBS, and sectioned into 40-um slices. For detection of phosphorylated synuclein aggregates, tissue slices were blocked with 5% BSA and 5% NGS in Triton-X 0.3% in PBS for 1 h and incubated with primary antibodies phospho-synuclein 81A (Biolegend #825701 1:1500); anti-RFP in blocking solution overnight at 4°C. The next day, brain slices were washed with PBS and incubated with secondary antibodies (Goat anti-mouse IgG2a Alexa 647 ThermoFisher Scientific #A21241 1:2000) for 2 hrs. in 3% NGS in PBS at RT. Brain slices were mounted in Superfrost Plus slides and with Citifluor MWL-488 (Electron Microscopy Sciences #17977-150) and mixed with Citifluor AF300 (Electron Microscopy Sciences #17977-25) in a 9:1 ratio. Slides were cured for 72 hrs. to reach optimal refractive index before imaging.

### Fluorescence confocal microscopy

Samples were imaged on an Andor Dragonfly spinning-disk confocal (Oxford Instruments) integrated with a Nikon Eclipse Ti2-E inverted microscope. Images were acquired via 4.2 MP Andor Zyla sCMOS camera (6.5 µm pixels, ∼2048 × 2048 resolution) using a 60×/1.4 NA oil objective at 1x magnification, using a multi-position z-stack protocol. For HEK experiments, total Z-range = 0.5 µm; step size = 0.21 µm; 3 optical sections. For neurons, total Z-range = 1 or 2 um; step size = 0.21 µm; 5 or 10 optical sections, respectively. The center of the z-stack was manually set for each position. Within each experiment and comparable group, all sections were imaged using identical microscope settings, ensuring consistency for within-experiment comparisons. For mouse tissue, 10 um Z-stack sections (0.5 um optical sections) were imaged with an Andor Dragonfly using a 20x objective at 1x magnification.

### Image analysis

All image analyses were performed on maximum intensity projections generated from raw z-stack images. Custom ImageJ/Fiji macros were developed to automate processing and implement blinded quantification to reduce bias during analysis. These scripts are deposited on GitHub (DOI: 10.5281/zenodo.20816932), see the Key Resources Table.

*HEK293 cell Proximity Ligation Assay (PLA)*: For quantification of PLA puncta in HEK cells (Fig. 1), multichannel images of individual GFP-positive cells were isolated from max projection files. A GFP-based ROI was generated for each cell using an image-specific threshold chosen to capture the cell boundary. Baseline PLA signal cutoff was established via thresholding to define true punctate PLA signal. Local maxima were detected using the Find Maxima function, with prominence set to approximately 10% of the average PLA thresholding cutoff. Puncta were then quantified using Analyze Particles using the same thresholding cutoff and minimum particle size of 6 pixels (0.1004 µm/pixel scale). Resulting puncta counts were then normalized to the GFP ROI area as puncta per 10 μm^2^. Custom codes used for this analysis can be found deposited on GitHub and Zenodo: https://doi.org/10.5281/zenodo.20721517.

*Neuron PLA.* For quantification of the distance between PLA puncta and vGlut1 puncta in neurons (Fig. 1), multichannel images of neurons were isolated from max projection files. MAP2-positive dendritic segments were selected as ROIs. Each blinded ROI was manually thresholded for the intensity of the PLA and vGlut1 puncta. Local maxima were detected using the Find Maxima function, with prominence set to approximately 10% of the average PLA thresholding cutoff. Puncta were then quantified using Analyze Particles using the same thresholding cutoff and minimum particle size of 6 pixels for PLA and 10 pixels for vGlut1 (0.1004 µm/pixel scale). Nearest neighbor analysis was then performed using a custom macro to compare centroid coordinates of PLA and vGlut1 puncta. For each PLA punctum, the distance to the closest vGlut1 punctum was measured. These PLA-vGlut1 centroid distances were displayed as a frequency distribution. Custom codes used for this analysis can be found deposited on GitHub and Zenodo: https://doi.org/10.5281/zenodo.20721506; https://doi.org/10.5281/zenodo.21053655.

*Surface binding and internalization.* For binding and internalization studies in neurons (Fig. 1), 4-µm z-stacks acquired at 0.2-µm optical intervals were converted into z-projected TIFF images. Surface-bound PFF was quantified by measuring the area coverage of 2F11-positive puncta within a neuronal ROI defined by the mCherry signal from the lentiviral reporter. A minimum puncta size 0.08 µm² and a threshold adjusted to the baseline signal was applied for puncta detection. To quantify internalized PFFs, all 488-positive puncta were first detected. Puncta colocalizing with 2F11-positive surface-bound PFFs, defined as having at least 20% overlap, were excluded. The remaining 488-positive puncta within the mCherry-defined neuronal ROI were considered internalized PFFs. Internalized PFF area was then normalized to the total neuronal area, as determined by the mCherry reporter signal. Custom codes used for this analysis can be found deposited on GitHub and Zenodo: https://doi.org/10.5281/zenodo.25059885; https://doi.org/10.5281/zenodo.25059980.

*α-Syn pathology in vitro.* For quantification of p-α-syn accumulation within neurons (Fig. 2), image-specific thresholding of MAP2 signal was used on multichannel images to set neuronal ROI boundaries. Using a baseline cutoff for p-α-syn signal, percent coverage within the MAP2 ROI was then calculated. Custom codes used for this analysis can be found deposited on GitHub and Zenodo: https://doi.org/10.5281/zenodo.20721500.

*ALFA-Neurexin-1 and synaptic puncta density.* For quantification of the density and synaptic localization of surface Nrxn-ALFA and Nrxn-dHS-ALFA and synaptic proteins (Fig. S3-S6), multichannel images of neurons were isolated from max projection files. MAP2-positive dendritic segments were selected as ROIs. Each blinded ROI was manually thresholded for the intensity of proteins of interest. Local maxima were detected using the Find Maxima function, with prominence set to approximately 10% of the average PLA thresholding cutoff. Puncta were then quantified using Analyze Particles using the same thresholding cutoff and appropriate minimum particle size (8 pixels for PSD-95 and surface Nrxn-ALFA, 10 pixels for Bassoon. vGlut1, and Homer with 0.1004 µm/pixel scale). The density of individual puncta were then computed per 10 µm of dendrite length. Colocalization analysis was performed using a custom macro to assess the overlap of puncta from 2 proteins of interest. Colocalization analysis was used to identify putative excitatory synapses by finding bassoon puncta which overlapped at least 25% with PSD-95 puncta (Fig. S3) or vGlut1 with Homer (Fig. S5). For ALFA localization at synapses, synaptic bassoon puncta underwent additional colocalization analysis with the surface Nrxn-ALFA puncta, again with a cutoff of 25% overlap, which revealed the density of excitatory synapses with a Nrxn-ALFA punctum. Custom codes used for this analysis can be found deposited on GitHub and Zenodo: https://doi.org/10.5281/zenodo.20721506; https://doi.org/10.5281/zenodo.21053655.

*α-Syn pathology in vivo*. For pathology analysis in Nrxn1/2/3 cKO mice (Fig. 3), 10-µm z-stacks acquired at 0.5-µm optical intervals were converted into z-projected TIFF images. For pSyn quantification, images were thresholded to identify pSyn-positive signal, and the area occupied by the positive signal was measured. GFP-positive neurons were quantified by applying an intensity threshold to identify GFP-positive structures, followed by particle analysis to detect and count individual GFP-positive neurons. Custom codes used for this analysis can be found deposited on GitHub and Zenodo: https://doi.org/10.5281/zenodo.25060087.

### Statistical analysis

Data were analyzed using jamovi ^42^ and graphs were generated using GraphPad Prism 11.0.0. Reported values are estimated marginal means (EMMs) ± standard error of the mean (SEM) from the fitted statistical model. Linear mixed-effects models (LMMs) were used to account for the hierarchical sampling structure of our in vitro studies, including experimental preparations as biological replicates and individual coverslips within experiments as technical replicates. As multiple images were acquired per coverslip, all independent observations were included in the model to preserve data structure and variability and allow accurate estimation of both fixed- and random-effect variance. Variables such as treatment and condition were included as fixed effects, with interaction effects included when appropriate. Coverslips nested within experiment were modeled as random effects, allowing for analysis of all observations without averaging or collapsing data. This model structure accounts for correlation among observations from the same coverslip or experiment and reduces the risk of pseudoreplication. In some cases, random-effect variance approached zero or resulted in a singular fit, typically because the number of experimental replicates was too small for reliable estimation of variance. In these instances, experiment was modeled as a fixed effect to account for experiment-level variability and to allow stable estimation of coverslip-level random effects. Ordinary least squares models (OLS) were used for datasets that did not require examination of random effects. Log transformations were applied to datasets exhibiting skewed, non-normal distribution to improve normality, stabilize variance, and accommodate zero-inflated data prior to analysis. Sample sizes and data presentation details are provided in the figure legends.

## Data Availability

All resources used and generated in this study, including datasets, image sets, protocols, reagents, and strains, have been compiled in the Key Resources Table and deposited on Zenodo (DOI: 10.5281/zenodo.20816932).

## Code Availability

All software/code used in this study has been compiled in the Key Resources Table and deposited on Zenodo. (DOI: 10.5281/zenodo.20816932)

## Acknowledgments

We want to thank Dr. Lulu Chen (University of California Irvine Medical School) for sharing Neurexin1/2/3 cKO mice, Dr. Laura Volpicelli-Daley (University of Alabama, Birmingham) for sharing α-syn pre-formed fibrils and discussions, and Dr. Sreeganga Chandra for project input, and acknowledge Dr. Tina Matos for her contribution as our ASAP Project Manager.

## Author Contributions

All authors conceived approaches. M.I. performed and analyzed neuronal culture studies (Fig 1. a-f; Fig. 2; Fig. S1-S6), developed imaging, quantification, and statistical approaches (Fig. 1-3, S1-S8), and provided manuscript input.

D.P.A. performed in vitro internalization studies (Fig. 1 g-i), mouse injections, analyzed immunohistochemical data (Fig. 3; Fig. S7-8), and provided manuscript input. D.J. performed and analyzed proximity ligation (Fig. 1b-c) and construct validation studies (Fig. S3 b-c). J.W. initiated neuronal culture approaches for pathology studies, and T.B., supervised M.I., D.P.A., D.J., and J.W., and wrote the manuscript.

## Additional Information

Extended data is available for this paper.

---

**Extended Data Fig. 1.**
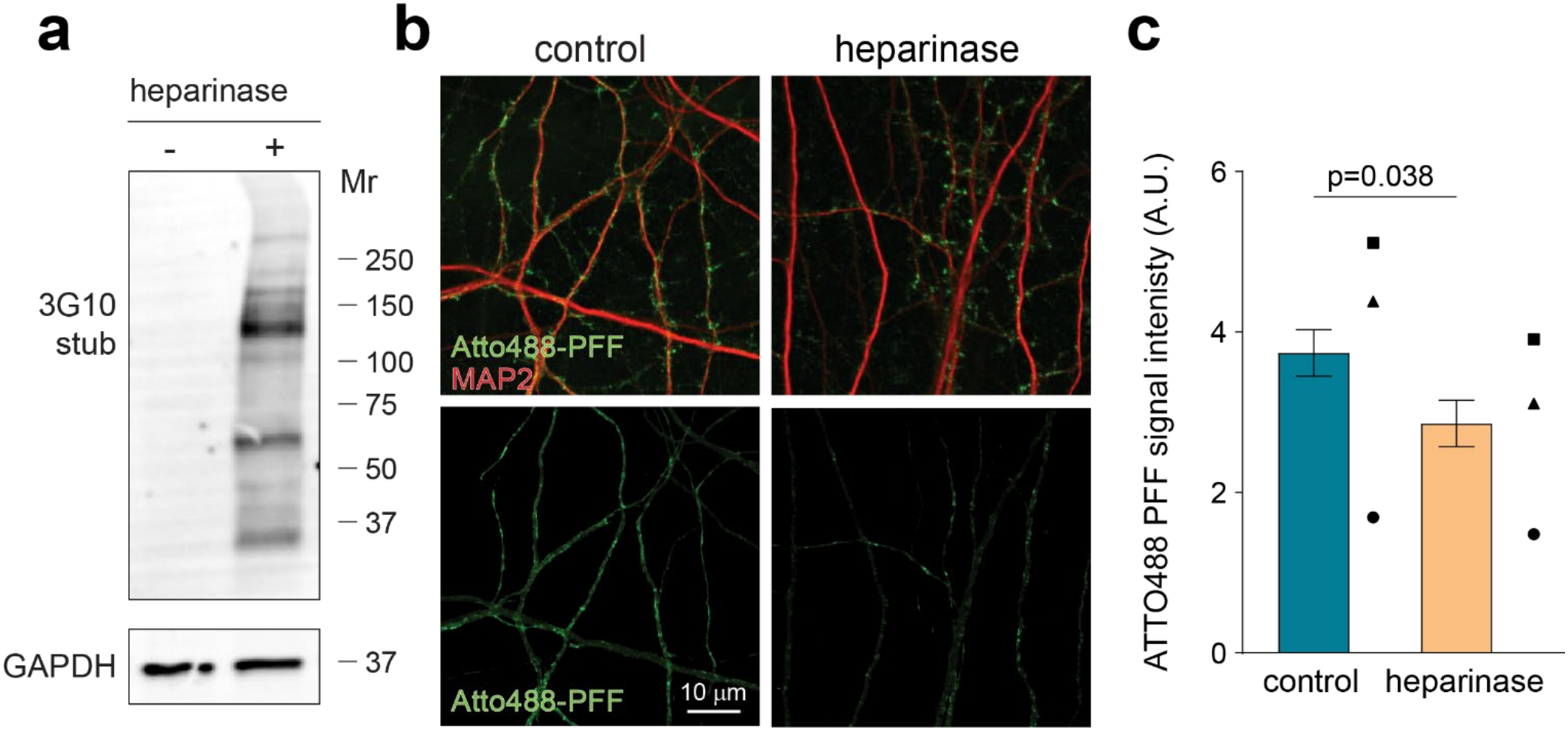
Heparan sulfate (HS) dependence of PFF surface binding to neurons. (**a**) Biochemical validation of HS cleavage in neuronal cultures treated without and with heparinase. Upper blot: 3G10 antibody detecting the HS stub after heparinase cleavage. Lower: GAPDH loading control. (**b**) Confocal images of neuronal cultures treated without (-) or with (+) heparinase for 2 hours, followed by 2-hour exposure to Atto488-PFFs (green). MAP2 marks dendrites (red). (**c**) Quantification of Atto488-PFF signal intensity within MAP2-positive masks from images as in (b). EMM ± SEM from linear mixed model analysis of average signal intensity after background subtraction (n=265 observations from 28 coverslips across 3 independent experiments, with symbols representing experimental averages). A significant reduction in Atto488-PFF signal was observed in the heparinase-treated condition compared to control.

**Extended Data Fig. 2.**
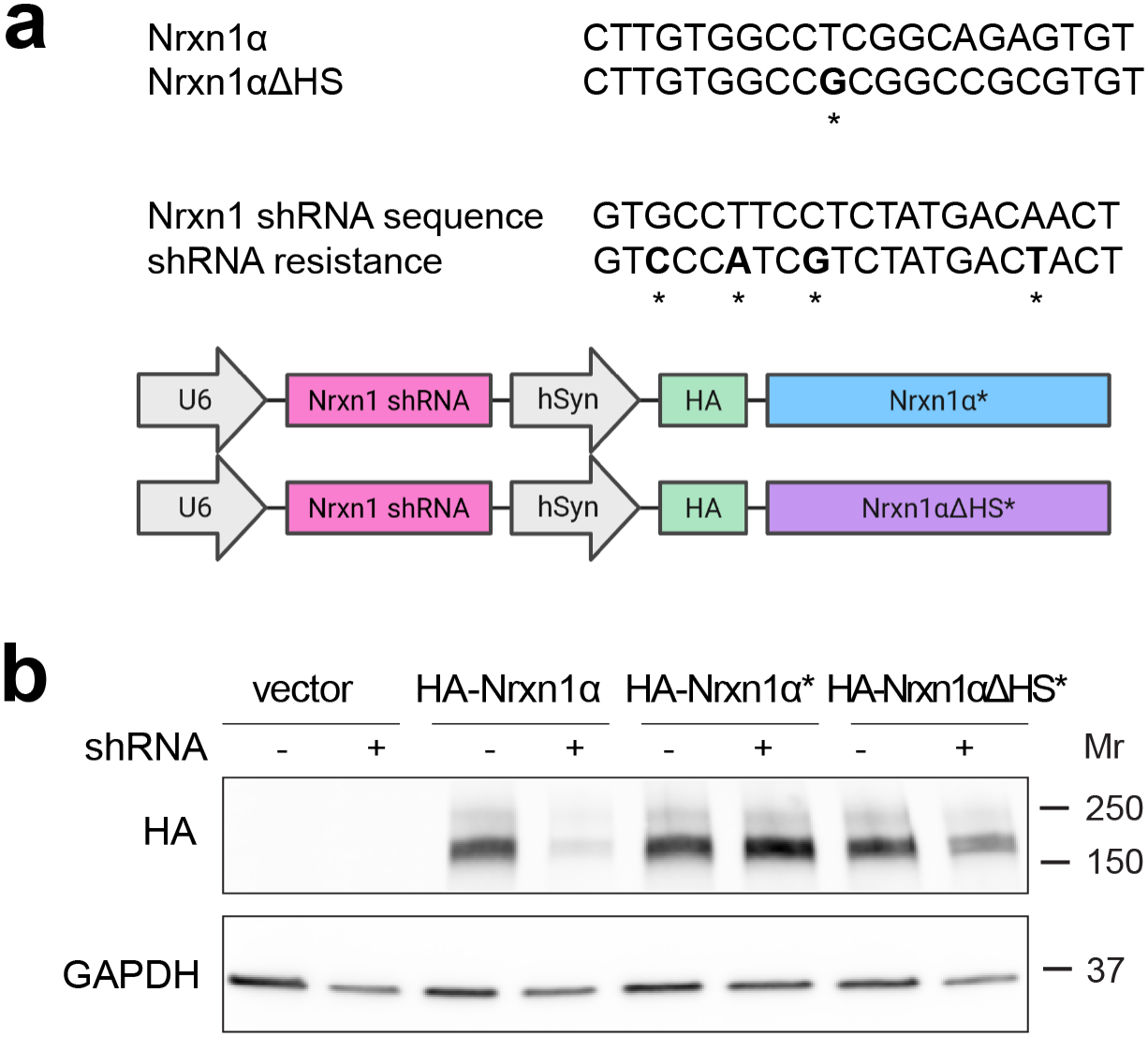
**Neurexin-1**α **knockdown and re-expression validation.** (**a**) Sequences for generation of shRNA and selective expression vectors and design of lentiviral shRNA knockdown with Synapsin promoter-driven re-expression of the indicated shRNA-resistant constructs. (**b**) Immunoblots of lysates of HEK293 cells that were co-transfected with control shRNA or shRNA against Nrxn1 and either control vector, HA-Neurexin-1α, shRNA-resistant HA-Neurexin-1α*, or the shRNA-resistant heparan sulfate mutant HA-Neurexin-1αΔHS*. Top, immunoblot detecting HA-tagged Neurexin constructs. Bottom, immunoblot for GAPDH as loading control.

**Extended Data Fig. 3.**
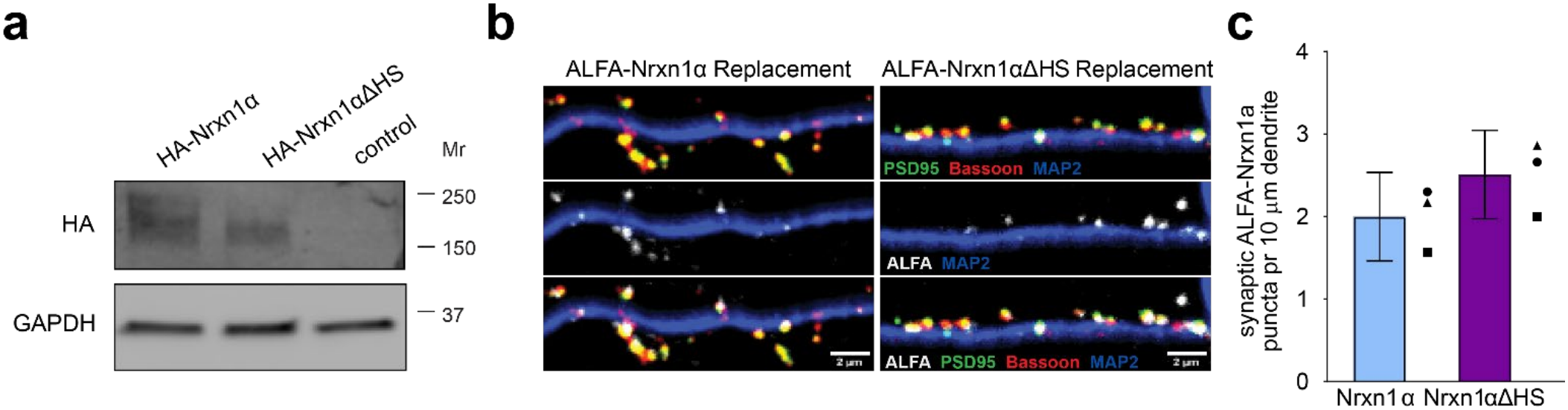
**Expression analysis of wild-type and ΔHS Neurexin-1α**. (**a**) Biochemical analysis of knockdown/re-expression in neuronal cultures transduced with lentivirus encoding Nrxn1 shRNA and shRNA resistant HA-tagged Neurexin-1α or Neurexin-1αΔHS. Upper blot: HA detection of HA-Neurexin-1α variants. Lower: GAPDH loading control. Standardized ug amounts loaded. (**b**) Confocal images of primary neurons after knockdown and re-expression of ALFA-epitope tagged Neurexin-1α and the ΔHS (white) show their synaptic co-localization with presynaptic Bassoon (red) and postsynaptic PSD-95 (green) along dendritic MAP2 (blue) segments. (**c**) Analysis of synaptic ALFA-Neurexin-1α puncta density along dendrites from images as in (b). EMM ± SEM derived from a linear mixed-effects model to account for hierarchical sampling (n=448 observations from 18 coverslips across 3 independent experiments). Symbols depict the average value for each condition per experimental round.

**Extended Data Fig. 4.**
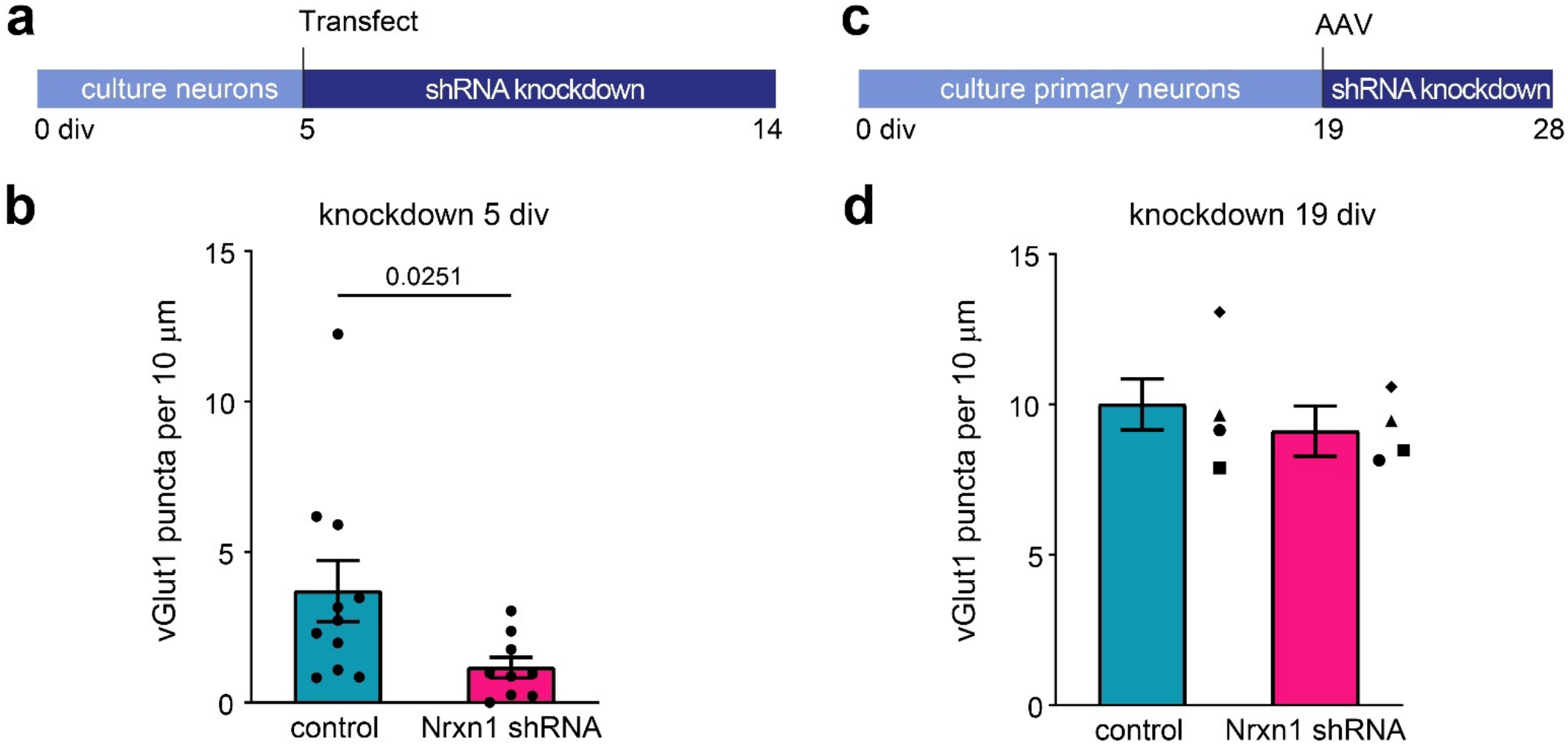
Synapse loss after Neurexin-1 knockdown during neuronal development but not in mature neurons used for pathology analyses. (a) Experimental timeline for early Neurexin-1 shRNA knockdown in primary neurons via lipofection at 5 div and fixation for immunostaining at 14 div. (b) Following the timeline in (a), vGlut1 puncta density was reduced in cultured neurons after early knockdown at 5 div (Mean ± SEM, Mann-Whitney U test, p=0.025; n=20 observations from one experimental round depicted as individual symbols) The Mann-Whitney test was selected to account for unequal variances and non-normal distribution. (c) Experimental timeline for late knockdown of Neurexin-1 in cultured neurons via AAV transduction at 19 div and fixation for immunostaining at 28 div. (d) vGlut1 puncta density was unchanged after late knockdown at 19 div. EMM ± SEM derived from a linear mixed effects model (n=634 observations from 16 coverslips across 4 independent experiments, with experiment averages depicted as matched symbols). Differences in control synapse densities are likely due to the different maturation stage of neurons analyzed at 14 and 28 div.

**Extended Data Fig. 5.**
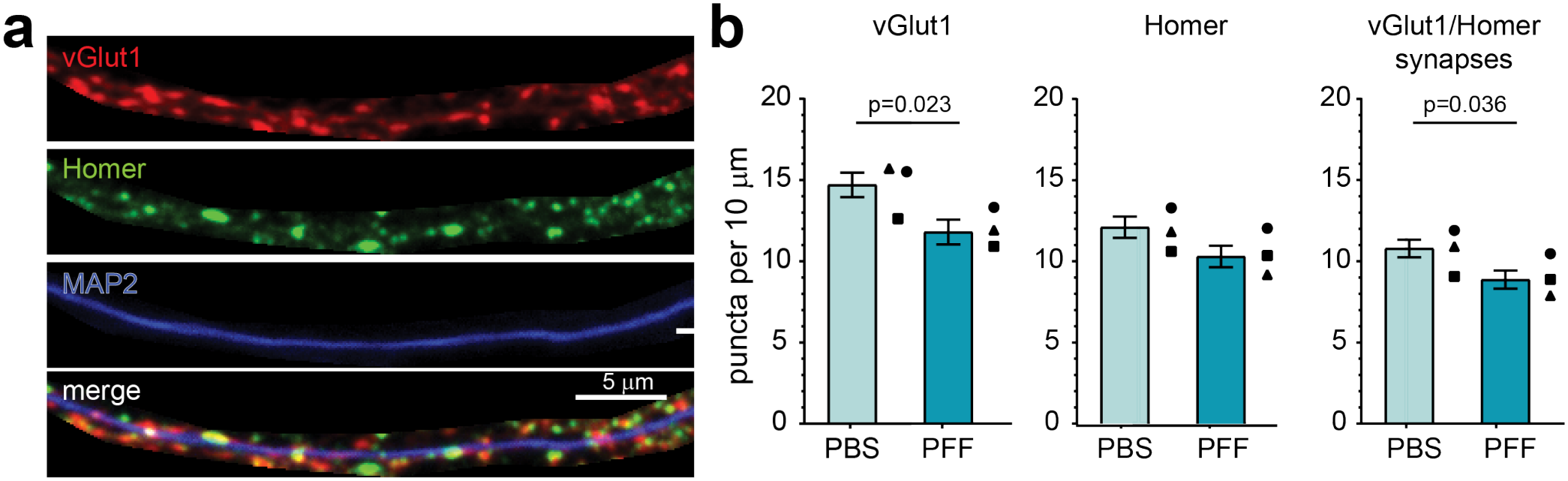
Validation of synapse loss in the presence of α-syn pathology in cultured neurons. (**a**) Representative confocal image of presynaptic vGlut1 (red), postsynaptic Homer (green), and dendritic MAP2 (blue) from a representative dendritic region of interest (ROI) for synaptic puncta analysis in neuronal cultures treated with PFFs. (**b**) Quantification of presynaptic vGlut1 and postsynaptic Homer puncta densities along dendritic segments in cultures after 7-day PFF or PBS control treatment. PFF treatment significantly reduced vGlut1 puncta density and the density of synapses identified as colocalized pre/post vGlut1/Homer puncta. EMM ± SEM derived from linear mixed-effects model analyses (n=141 observations from 12 coverslips across 3 independent experiments, with matched symbols depicting experimental averages).

**Extended Data Fig. 6.**
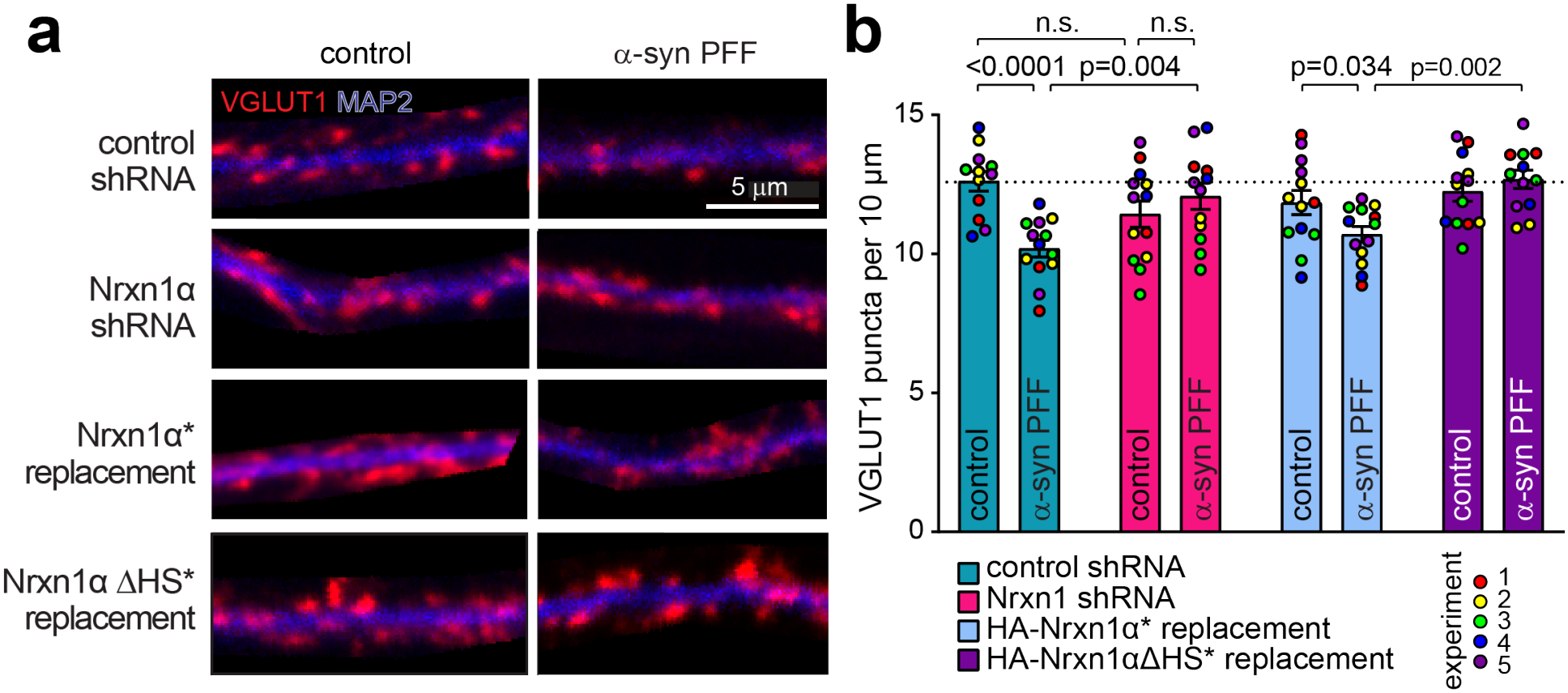
Synapse loss in the presence of α-syn pathology requires Neurexin-1. (**a**) Representative confocal images of presynaptic vGlut1 puncta (red) along MAP2-positive dendritic segments (blue) in primary rat cultures after transduction at 19 div with control shRNA, Nrxn1 shRNA, or Nrxn1 shRNA together with the indicated shRNA-resistant Neurexin-1α variants marked by asterisks. Starting at 21 div, this was followed by 7-day PFF treatment, as per the timeline of Fig. 2. (**b**) Quantification of vGlut1 puncta density imaged as in (a) shows that α-syn fibril treatment reduced synaptic vGlut1 density in the control shRNA condition. Dotted line represents EMM of control, untreated cultures as a baseline. This α-syn fibril effect was abrogated by Neurexin-1 knockdown and restored in the wild-type Neurexin-1α replacement condition. Neurexin-1αΔHS replacement did not restore synapse loss after fibril addition. EMM ± SEM from a linear mixed model (n=1790 observations from 101 coverslips across 5 independent experiments. Individual points represent averages of individual coverslips, grouped by experimental round by color. The extent of synapse loss induced by fibrils was modest, likely because they were added late, after Neurexin-1 knockdown at 19 div, as required to avoid developmental synapse loss.

**Extended Data Fig. 7.**
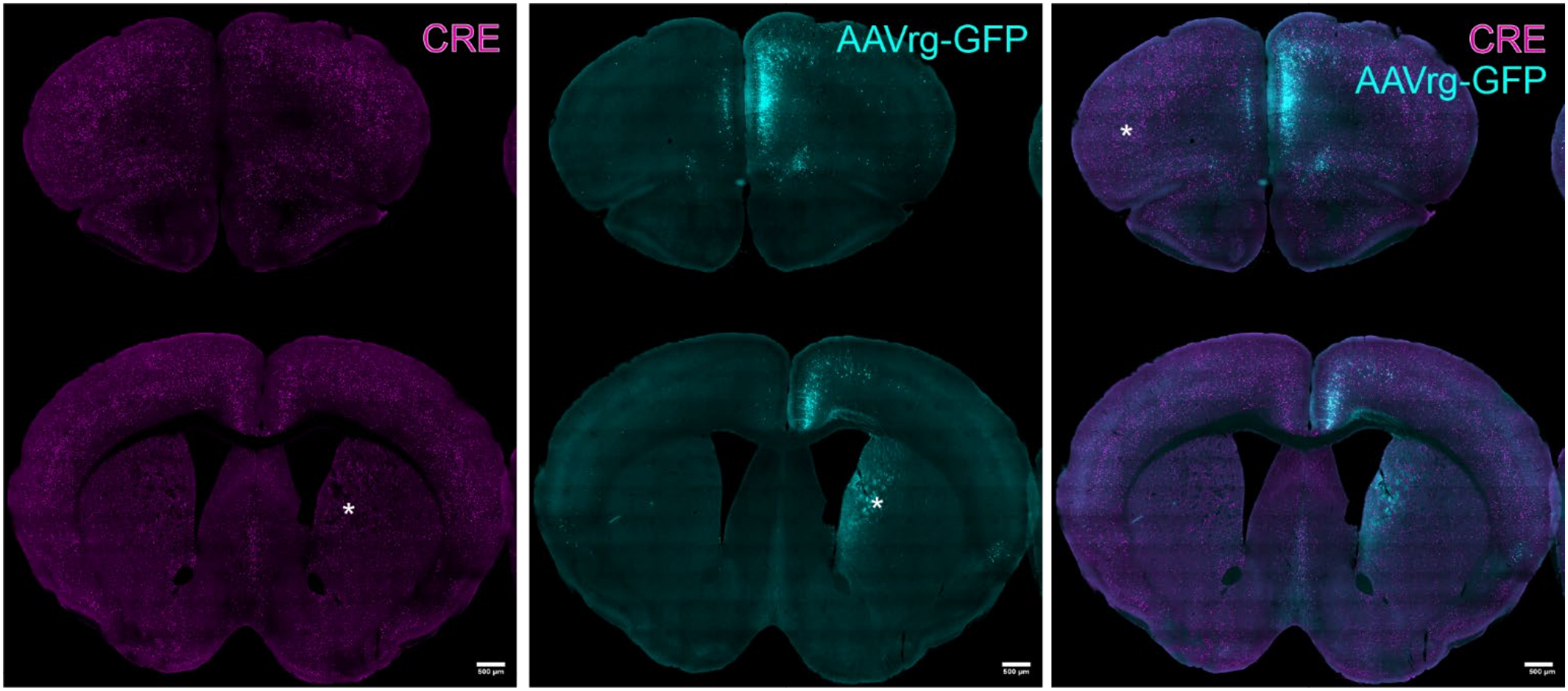
Retroorbital CRE expression pattern. Cre expression 5 weeks following retroorbital injection of 1x10^11^ GC of PhP.eB AAV-hSyn-CRE-2PA-dTomato in 10-month-old mice. Cre immunostaining (magenta) shows high levels in cortical layers 2/3, 5, and 6. Retrograde AAVrg-GFP (cyan) was co-injected into the striatum with PFFs 3 weeks after CRE virus injection. GFP staining can be seen in the injection site marked by an asterisk and in projecting neurons in the ACC and M2 areas.

**Extended Data Fig. 8.**
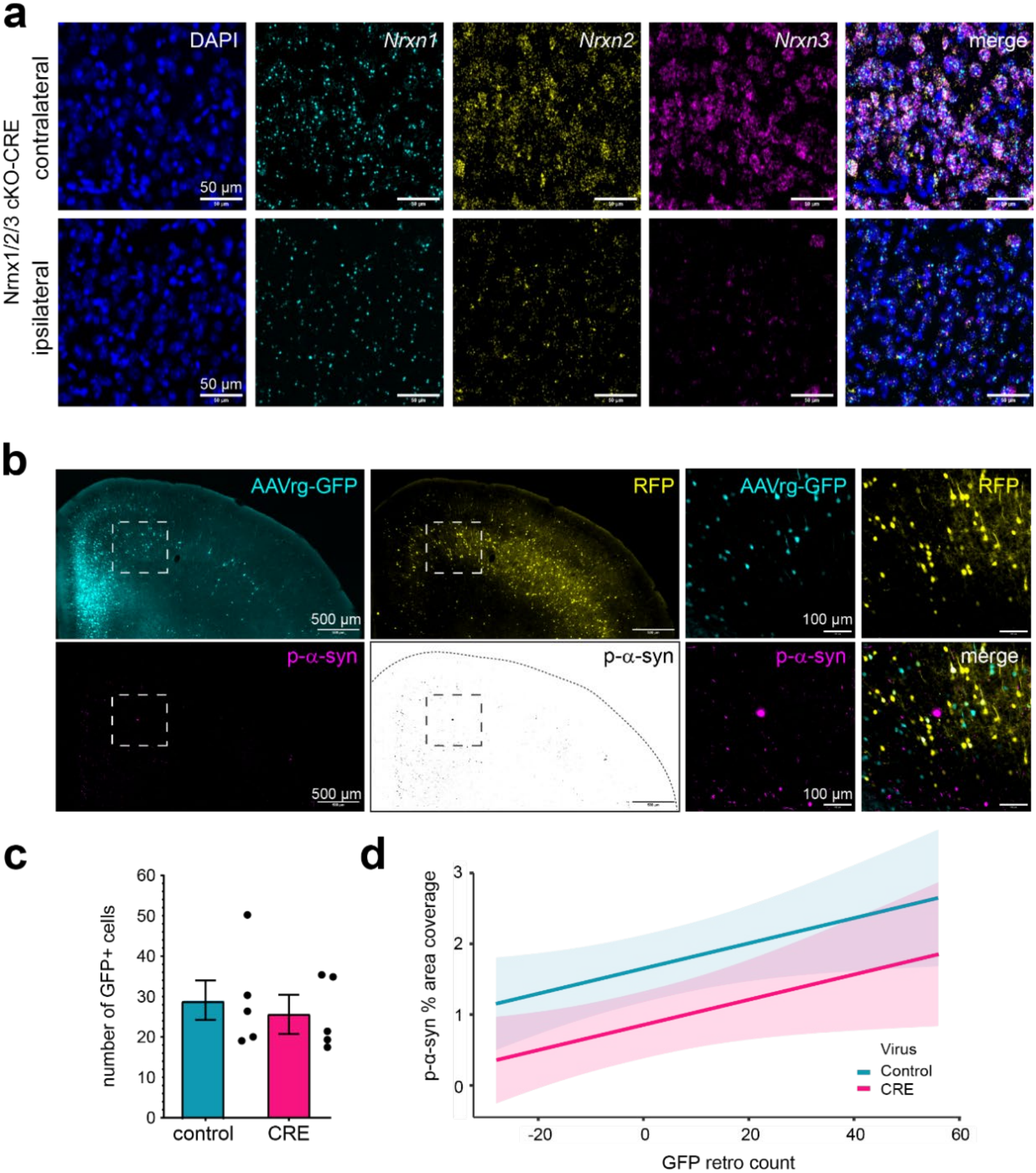
Validation of the Neurexin cKO model and the targeted analysis of cortical projection neurons. (**a**) RNAscope of Neurexin transcripts in vivo in layer 5 of the secondary motor cortex. Intracortical unilateral injection of CRE virus resulted in reduction of Neurexin-1/2/3 transcripts compared to the contralateral side after 3 weeks. (**b**) Application of the co-injection approach for targeted analysis of pathology in cortical projection neurons. Confocal images show PFC regions with overlap of layer 5 projection neurons exposed to striatally co-injected α-syn fibrils and retrograde AAV (AAVrg-GFP, cyan) and retroorbitally injected Cre (RFP, yellow) from both injections. p-α-syn accumulation in those regions is shown in magenta and black/white. (**c**) GFP-positive cell counts were not significantly changed between conditions, ruling out potential effects of cKO on cortical projections and cell density. EMM ± SEM from a linear mixed-effects model (n=89 observations collected across 3 batches from 5 control and 5 CRE animals). Individual points show averaged values per animal. (**d**) A strong positive correlation between cortical p-α-syn accumulation and GFP was observed, supporting that the extent to which projection neurons were exposed to areas with injected fibrils determined the extent of pathology. This validated the inclusion of GFP counts as a covariate in our statistical model.

